# *APOE4* drives stage-specific brain lipid dyshomeostasis in Alzheimer’s disease

**DOI:** 10.64898/2026.12.01.770658

**Authors:** Chia-Chen Liu, Zhiyuan Ning, Jeff Y.L. Lam, Shijia Wang, Xi Liu, Kai Lee Tse, Jingxuan Wang, Wenjun Zhang, Zhen Wang, Him K. Shrestha, Zonghua Li, Yuka A. Martens, Na Wang, Yixuan Chen, Emily L. Ricq, Pingbo Huang, Michael DeTure, Takahisa Kanekiyo, Ronald C. Petersen, Melissa E. Murray, Dennis W. Dickson, Junmin Peng, Xianlin Han, Chen Ming, Guojun Bu

**Affiliations:** Division of Life Science and State Key Laboratory of Nervous System Disorders, The Hong Kong University of Science and Technology, Clear Water Bay, Hong Kong, China; Department of Neuroscience, Mayo Clinic, Jacksonville, Florida, USA; MOE Frontiers Science Center for Precision Oncology, University of Macau, Macau SAR, China; Department of Public Health and Medicinal Administration, Faculty of Medicine, University of Macau, Macau SAR, China; Department of Biological Sciences, Faculty of Science, University of Macau, Macau SAR, China; Institute of Artificial Intelligence and Brain Sciences, University of Macau, Macau SAR, China; Departments of Structural Biology and Developmental Neurobiology, St. Jude Children’s Research Hospital, Memphis, Tennessee, USA; Department of Chemical and Biological Engineering, The Hong Kong University of Science and Technology, Clear Water Bay, Hong Kong, China; Kisbee Therapeutics, Cambridge, Massachusetts, USA; Department of Neurology, Mayo Clinic, Rochester, Minnesota, USA; Barshop Institute for Longevity and Aging Studies, University of Texas Health Science Center at San Antonio, San Antonio, Texas, USA

## Abstract

The apolipoprotein E ε4 (*APOE4*) allele is the strongest genetic risk factor for Alzheimer’s disease (AD), yet how it disrupts brain lipid homeostasis remains unclear. Here, by integrating deep lipidomics with proteomic and single-nucleus transcriptomic profiling of postmortem brains from a neuropathologically balanced human cohort, we uncovered distinct, stage-dependent lipid perturbations associated with *APOE4*. Prior to AD onset, *APOE4* carriers exhibit a selective depletion of cerebral docosahexaenoic acid (DHA) linked to potassium channel dysfunction, despite elevated plasma levels, indicating an early impairment in periphery-to-brain lipid transport. In pathological AD, *APOE4* promotes the cerebral accumulation of immature, less-unsaturated cardiolipin, a critical inner mitochondrial membrane lipid whose remodeling defects are linked to respiratory supercomplex destabilization and neuroinflammation. Integrated proteomics and mediation analyses further implicate the translocator protein (TSPO) as a key effector connecting impaired cardiolipin deacylation to accelerated tau phosphorylation and microglial dysfunction. Functionally, administering recombinant apoE3 lipid discs reduces cerebral lipid accumulation by promoting lipid efflux and attenuates amyloid pathology by driving microglia toward a protective, *GPNMB*-expressing phagocytic state. Together, these findings map a stage-specific breakdown of brain lipid homeostasis driven by *APOE4* and demonstrate that restoring lipid homeostasis represents a viable therapeutic strategy for AD.

## Main

Alzheimer’s disease (AD) is neuropathologically defined by amyloid-β (Aβ) plaques and tau neurofibrillary tangles, yet human genetic and molecular studies increasingly implicate lipid dysregulation as a key driver of pathogenesis^1–3^. The brain relies on a specialized lipidome to sustain membrane organization, synaptic function, myelination, mitochondrial bioenergetics, and intercellular communication ^2^. Major AD risk genes, including *APOE*, *ABCA7*, *CLU* and *TREM2*, converge on interconnected pathways governing lipid metabolism, endosomal trafficking, and immune regulation^1,3^, indicating that disruption of these networks erodes cellular resilience and accelerates neurodegeneration. Among these risk factors, the apolipoprotein E ε4 (*APOE4*) allele confers the greatest genetic risk for AD and profoundly alters cerebral lipid homeostasis^1,4^. In human induced pluripotent stem cell (iPSC)-derived astrocytes, apoE4 promotes lipid accumulation and impairs lipid droplet turnover^5,6^. ApoE4 also perturbs microglial lipid metabolism and impairs cellular responses to myelin injury and amyloid pathology in mouse models^7,8^. Consistent with these model studies, *APOE4* homozygosity in postmortem human AD brains is associated with increased lipid droplet-accumulating microglia (LDAM), which exhibit inflammatory responses, impaired phagocytic function and neurotoxic effects^9^. Despite these insights, how *APOE4* reshapes the human brain lipidome across AD progression, and how these shifts drive disease vulnerability, remain unclear.

Here, we integrated deep lipidomics with proteomic, single-nucleus transcriptomic, and biochemical analyses of human temporal cortex across *APOE* genotypes and disease stages, paired with plasma lipidomics and functional studies in mouse and human cellular models. We uncover distinct, stage-dependent *APOE4* lipid perturbations: Prior to AD onset, *APOE4* carriers exhibit selective cerebral depletion of docosahexaenoic acid (DHA)-containing lipids alongside elevated circulating DHA species, pointing to disrupted periphery-to-brain lipid transport that links to neuronal potassium channel dysregulation and altered membrane currents; in pathological AD, *APOE4* promotes the accumulation of immature, less-unsaturated cardiolipin, which associates with mitochondrial respiratory supercomplex destabilization, microglial inflammatory activation and phosphorylated tau burden. Finally, administering recombinant apoE3 lipid discs reduces amyloid plaque load and associated lipid accumulation in mice by driving microglial lysosomal and phagocytic reprogramming. Together, these findings define a stage-specific breakdown of *APOE4*-driven brain lipid homeostasis and provide preclinical support for therapeutic strategies aimed at restoring lipid balance in AD.

### Lipidomics-centered multi-omics profiling of control and AD human brains across *APOE* genotypes

To investigate *APOE* genotype-associated lipid alterations in AD, we performed mass spectrometry (MS)-based shotgun lipidomic profiling on temporal cortex samples from 122 individuals, comprising 67 neuropathologically confirmed AD cases and 55 controls (Fig. 1a and Table 1). The cohort included *APOE2* carriers, *APOE3/3* homozygotes and *APOE4* carriers, with comparable age at death, sex distribution and postmortem interval (PMI) across diagnostic groups (Table 1 and Extended Data Fig. 1). To control for potential confounding by tissue composition, we assessed white matter content in each sample via anatomical dissection and mass spectrometric quantification of white- and grey-matter-enriched lipid species. Specifically, the ratio of *m/z* 726.4 (18:1/18:1 plasmenylethanolamine, enriched in white matter) to *m/z* 790.4 (18:0/22:6 diacyl-phosphatidylethanolamine, enriched in grey matter) served as a biochemical index of relative white matter content^10^ and was included alongside sex, age at death, and PMI as covariates in downstream analyses (Extended Data Fig. 2). In total, 274 lipid species passed quality control and were retained for further analysis.

**Figure 1.**
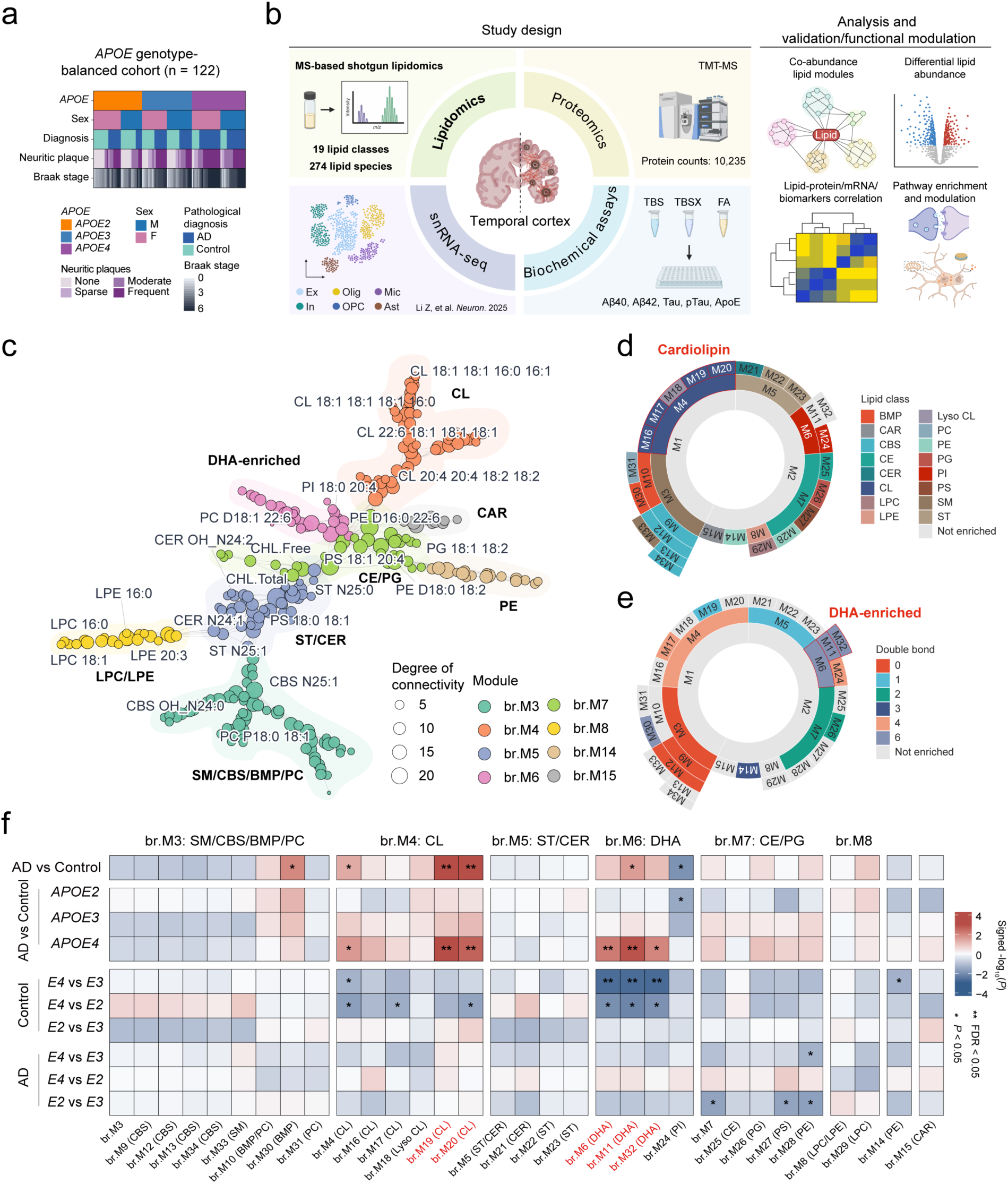
Lipidomics-centered multi-omics profiling reveals *APOE* genotype- and AD-associated lipid changes in postmortem human brains. **a**, Overview of the *APOE* genotype-balanced postmortem human brain cohort (n = 122), stratified by AD neuropathological diagnosis and *APOE* genotype. **b**, Schematic of the lipidomics-centered multi-omics study design integrating mass spectrometry (MS)-based shotgun lipidomics with matched proteomics, single-nucleus RNA sequencing (snRNA-seq), biochemical assays, and downstream validation. **c**, MEGENA co-abundance network identifying eight major brain lipid modules. Nodes represent lipid species colored by module membership and sized by connectivity degree; hub lipids are labelled. **d-e**, Sunburst plots showing enrichment of lipid classes (**d**) and double-bond features (**e**) across the eight modules (hypergeometric test with Benjamini-Hochberg false discovery rate [FDR] correction). Each module is annotated with its top enriched feature (FDR less than 0.05) or marked “Not enriched”. **f**, Heatmap of AD- and *APOE*-associated differences in module eigenlipids across overall AD versus control, within *APOE* genotype AD versus control, and within-AD or control pairwise *APOE* genotype comparisons. Statistical significance was assessed via two-way ANOVA (*APOE* genotype, diagnosis, and interaction) with estimated marginal mean contrasts and Benjamini-Hochberg adjustment across modules. Colors indicate signed -log_10_(*P*) values reflecting effect direction (*, nominal *P* < 0.05; **, FDR less than 0.05).

**Table 1.** Demographic and neuropathological characteristics stratified by *APOE* genotype.

|  |  | *APOE* genotype |  |  |  | Pairwise comparisons<sup>3</sup> |  |  |
| Characteristics | Overall<br>N = 122<sup>2</sup> | *APOE2* <sup>1</sup><br>N = 39<sup>2</sup> | *APOE3* <sup>1</sup><br>N = 40<sup>2</sup> | *APOE4* <sup>1</sup><br>N = 43<sup>2</sup> | Overall *P* <sup>3</sup> | *APOE2* vs *APOE3* | *APOE2* vs *APOE4* | *APOE3* vs *APOE4* |
|---|---|---|---|---|---|---|---|---|
| Age (years) | 85.1 ± 7.6 | 87.9 ± 7.1 | 84.8 ± 7.0 | 82.8 ± 7.9 | 0.008 | 0.151 | 0.006 | 0.421 |
| Sex |  |  |  |  | 0.851 | 0.827 | 0.827 | 0.827 |
| F | 65 (53.3%) | 22 (56.4%) | 20 (50.0%) | 23 (53.5%) |  |  |  |  |
| M | 57 (46.7%) | 17 (43.6%) | 20 (50.0%) | 20 (46.5%) |  |  |  |  |
| Pathological diagnosis |  |  |  |  | 0.003 | 0.367 | 0.005 | 0.038 |
| Control | 55 (45.1%) | 24 (61.5%) | 20 (50.0%) | 11 (25.6%) |  |  |  |  |
| AD | 67 (54.9%) | 15 (38.5%) | 20 (50.0%) | 32 (74.4%) |  |  |  |  |
| PMI (hours) | 11.0 (6.0, 18.0) | 13.0 (7.5, 21.0) | 10.0 (5.8, 15.3) | 11.0 (5.0, 18.0) | 0.297 | 0.364 | 0.513 | 0.528 |
| Braak stage | 4.0 (2.5, 5.0) | 3.0 (2.0, 4.8) | 3.8 (2.0, 5.0) | 5.0 (3.3, 6.0) | 0.004 | 0.873 | 0.008 | 0.008 |
| Neuritic plaque density |  |  |  |  | 0.002 | 0.184 | 0.001 | 0.040 |
| None | 32 (26.2%) | 17 (43.6%) | 12 (30.0%) | 3 (7.0%) |  |  |  |  |
| Sparse | 14 (11.5%) | 2 (5.1%) | 7 (17.5%) | 5 (11.6%) |  |  |  |  |
| Moderate | 28 (23.0%) | 10 (25.6%) | 7 (17.5%) | 11 (25.6%) |  |  |  |  |
| Frequent | 48 (39.3%) | 10 (25.6%) | 14 (35.0%) | 24 (55.8%) |  |  |  |  |

<sup>1</sup>The *APOE2* group included *APOE2/2* and *APOE 2/3* carriers, the *APOE3* group included *APOE3/3* homozygotes, and the *APOE4* group included *APOE3/4* and *APOE4/4* carriers.
<sup>2</sup>Data are presented as mean ± standard deviation (SD), median (25th–75th percentiles), or number (percentage).
<sup>3</sup>Group differences were assessed using one-way ANOVA for age, the Kruskal–Wallis test for PMI and Braak stage, and Fisher's exact test for categorical variables. Post hoc comparisons were performed using Tukey's HSD, Dunn's test, or pairwise Fisher's exact tests, respectively. *P* values were adjusted using Tukey's or the Benjamini–Hochberg method, as appropriate.

For each individual, temporal cortex tissue was used for parallel lipidomic, proteomic, and biochemical analyses, enabling direct multi-omic integration from the same tissue specimen. Deep tandem mass tag (TMT)-based quantitative proteomics identified 10,235 proteins across all 122 samples (Fig. 1b). Following normalization across TMT batches, proteomic data were adjusted for sex, age at death, and PMI. Separately, we quantified the levels of Aβ40, Aβ42, total tau, phosphorylated tau, and apoE by enzyme-linked immunosorbent assay (ELISA) (Fig. 1b). To resolve cell-type-specific molecular alterations, we further integrated single-nucleus RNA sequencing (snRNA-seq) data from a subset of the cohort; 57 age-, sex-, and *APOE* genotype-matched individuals^11^ (Fig. 1b). Together, these matched datasets enabled us to link *APOE* genotype- and AD-associated lipid alterations directly to protein networks, cell-type-specific transcriptional programs, and biochemical hallmarks of AD pathology.

To investigate the higher-order organization of *APOE* genotype-dependent lipid species beyond conventional differential abundance analysis, we applied multiscale embedded gene co-expression network analysis^12^ (MEGENA) to all 274 lipid species (Fig. 1c and Supplementary Table 1). The resulting hierarchical lipid modules were annotated by lipid class composition (Fig. 1d and Supplementary Table 1) and degree of unsaturation (0-6 double bonds across fatty acyl chains; Fig. 1e and Supplementary Table 1). Integrating these features across hierarchical levels enabled us to delineate the network architecture of brain lipids and examine how stage-dependent lipid remodeling differs across *APOE* genotypes. Notably, this analysis identified two lipid classes, docosahexaenoic acid (DHA)-containing lipids and cardiolipins, that exhibit distinct associations with *APOE4*- and stage-dependent lipid dyshomeostasis in AD (Fig. 1f and Supplementary Table 1).

### Reduced cerebral DHA-containing lipids in *APOE4* carriers before AD onset

We first compared the lipidomic profiles of AD neuropathology-negative controls across *APOE* genotypes. Differential abundance lipid analysis revealed significantly lower levels of multiple docosahexaenoic acid (DHA 22:6)-containing lipid species in *APOE4* carriers compared with *APOE3/3* individuals or *APOE2* carriers (Fig. 2a and Supplementary Table 2), indicating an association between *APOE4* genotype and DHA-containing lipid reduction before the onset of AD. Consistent with differential abundance lipid analysis, the DHA-enriched parent module M6 and its nested child modules br.M11 and br.M32 exhibited significantly lower eigenvector values in *APOE4* carriers than in *APOE3/3* homozygotes or *APOE2* carriers among controls (Fig. 1f and Fig. 2b-c), indicating that this network-level perturbation precedes AD onset. This concordance between individual lipid species and co-abundance modules further establishes a link between *APOE4* and cerebral DHA depletion before AD onset.

**Figure 2.**
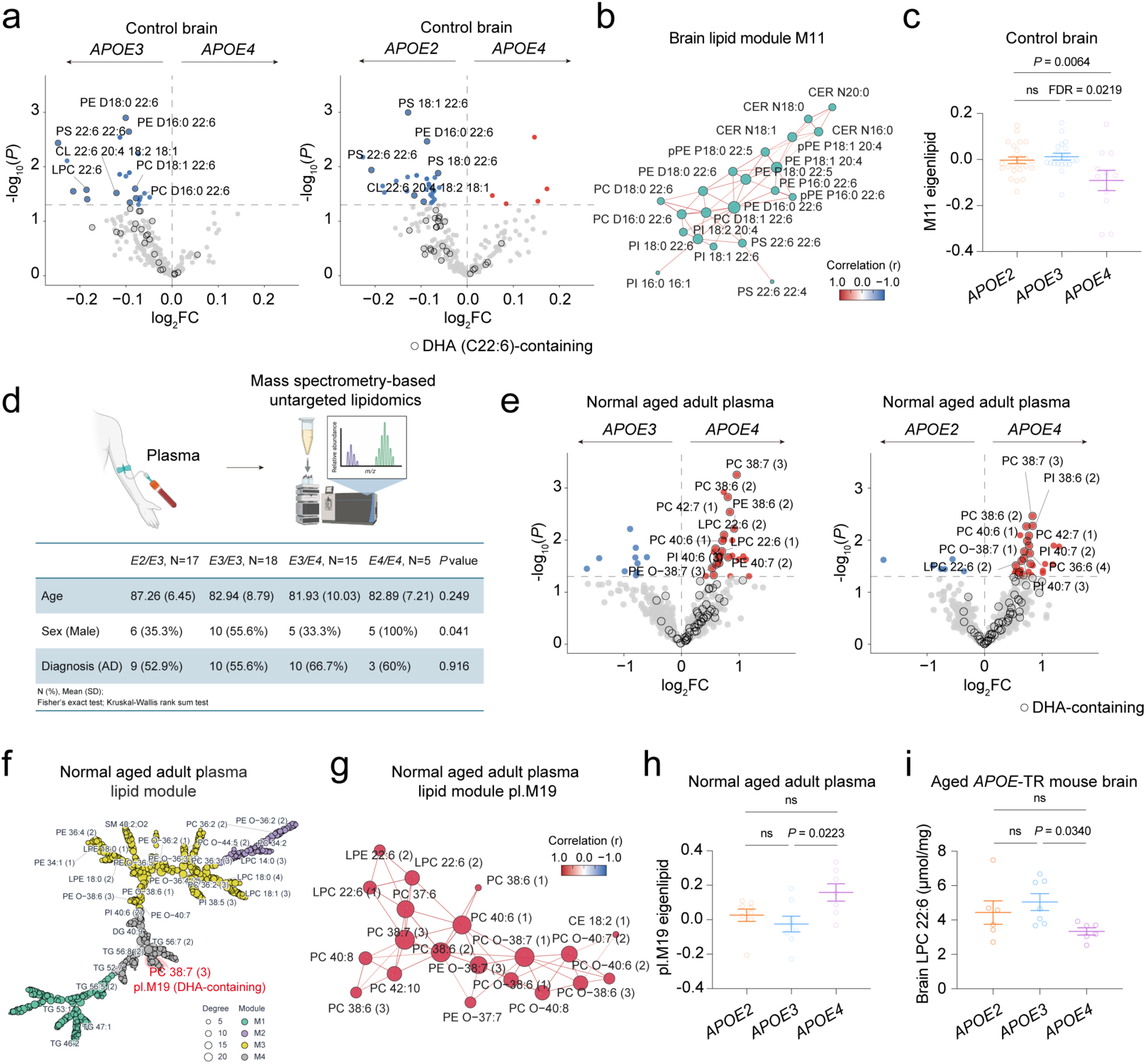
Reduced brain and elevated plasma levels of DHA-containing lipids in control *APOE4* carriers. **a**, Volcano plots of differentially abundant brain lipids in control *APOE4* versus *APOE3* (left) and *APOE2* (right) carriers. Docosahexaenoic acid (DHA, C22:6)-containing species are outlined in black; significantly increased, decreased, and non-significant lipids are shown in red, blue, and grey, respectively. **b**, Co-abundance network of brain lipid module M11, with nodes representing lipids and edge colors indicating pairwise correlations. **c**, Brain M11 module eigenlipid levels across *APOE* genotypes in control individuals. **d**, Demographic characteristics of the untargeted plasma lipidomics cohort, showing age, sex, and AD diagnosis as N (%) for categorical variables (Fisher’s exact test) and mean (SD) for continuous variables (Kruskal-Wallis test). **e**, Volcano plots of differentially abundant plasma lipids in control *APOE4* versus *APOE3* (left) and *APOE2* (right) carriers. DHA-containing species (LPC/LPE 22:6; PC, PE, PI, and PS 36:6, 38:6, 38:7, 40:6, 40:7, 42:6, and 42:7) are circled in black; compositional isomers are bracketed. **f-g**, Plasma lipid co-abundance network highlighting the DHA-enriched module pl.M19 and its hub lipid in red (**f**), with a detailed view of pl.M19 (**g**). **h**, Plasma module pl.M19 eigenlipid levels across *APOE* genotypes. **i**, Brain lysophosphatidylcholine 22:6 (LPC 22:6) concentrations in aged *APOE*-targeted replacement (*APOE*-TR) mice. Data in **c**, **h**, and **i** show mean ± s.e.m. Significance was determined via estimated marginal mean contrasts from two-way ANOVA (**c**) or one-way ANOVA with Tukey’s test (**h** and **i**).

To determine whether these *APOE4*-associated lipid alterations are conserved across species, we performed untargeted MS-based lipidomic profiling on cerebral cortex samples from 19 aged human *APOE*-targeted replacement (*APOE*-TR) mice (20-24 months of age, Table 2). This analysis revealed significantly lower levels of lysophosphatidylcholine-bound DHA (LPC-DHA) in *APOE4*-TR mice than in *APOE3*-TR and *APOE2*-TR mice (Fig. 2i). Since DHA is enriched in neuronal membranes and supports membrane fluidity, synaptic signaling, and plasticity^13^, early depletion of cerebral DHA may compromise neuronal integrity and increase susceptibility to AD.

**Table 2.** Age and sex distribution of *APOE*-TR mice.

| Characteristics | *APOE2* (n = 6) | *APOE3* (n = 7) | *APOE4* (n = 6) | Total (n = 19) |
|---|---|---|---|---|
| Age, months | 21.33 ± 0.82 | 22.21 ± 1.35 | 22.00 ± 0.00 | 21.87 ± 0.97 |
| Sex, n (%) |  |  |  |  |
| Female | 3 (50.0) | 4 (57.1) | 3 (50.0) | 10 (52.6) |
| Male | 3 (50.0) | 3 (42.9) | 3 (50.0) | 9 (47.4) |

Data are presented as mean ± standard deviation (SD) for age and number (percentage) for sex.

### Peripheral enrichment of DHA-containing lipids in cognitive unimpaired *APOE4* carriers points to impaired periphery-to-brain DHA transport

To compare circulating and cerebral lipidomic profiles, we performed untargeted MS-based lipidomics on plasma from an independent cohort of 55 cognitively unimpaired older adults (mean age, 84.0 years) with balanced distributions of age and *APOE* genotype (Fig. 2d). Differential abundance analysis revealed significantly higher levels of peripheral DHA-containing lipids^14^ in *APOE4* carriers than in *APOE4* non-carriers (Fig. 2e and Supplementary Table 3). Consistently, MEGENA identified a DHA-enriched plasma lipid module, pl.M22 (Fig. 2f-g and Supplementary Table 3), which was significantly elevated in *APOE4* carriers relative to *APOE3/3* homozygotes (*P* = 0.0223) and showed a non-significant trend toward elevation relative to *APOE2* carriers (Fig. 2h). No significant difference was observed between *APOE3/3* homozygotes and *APOE2* carriers (Fig. 2h).

To determine whether these *APOE* genotype-associated alterations emerge earlier in life, we performed plasma lipidomic profiling on an independent cohort of 40 young adults (mean age, 23.8 years) using the same analytical pipeline. Consistent with our findings in older adults, both differential abundance analysis and MEGENA (Extended Data Fig. 3) revealed significantly higher levels of DHA-containing lipids^14^ in *APOE4* carriers than in non-carriers. Together, these findings establish a robust association between *APOE4* and elevated circulating DHA-containing lipids in cognitively unimpaired individuals across the adult lifespan, indicating that peripheral DHA accumulation emerges in young adulthood and persists into older age.

Given the limited capacity of the brain to synthesize DHA *de novo*, cerebral DHA pools depend largely on the uptake of circulating DHA from peripheral sources. Circulating DHA crosses the blood-brain barrier (BBB) via two primary routes: as non-esterified DHA bound to albumin, which enters through passive diffusion or fatty acid transport proteins, and as LPC-DHA, which is actively imported by the major facilitator superfamily domain-containing protein 2A (MFSD2A) on brain microvascular endothelial cells^14^. Quantification of MFSD2A in temporal cortex lysates from control *APOE3/3* and *APOE4* carriers (Fig. 3h) revealed significantly lower MFSD2A protein levels in *APOE4* carriers than in *APOE3/3* homozygotes (Fig. 3i). Collectively, our human cohort analyses demonstrate that *APOE4* is associated with elevated circulating DHA-containing lipids across the adult lifespan alongside reduced cerebral MFSD2A expression, pointing to impaired periphery-to-brain LPC-DHA transport as a mechanism underlying early cerebral DHA depletion prior to AD onset.

**Figure 3.**
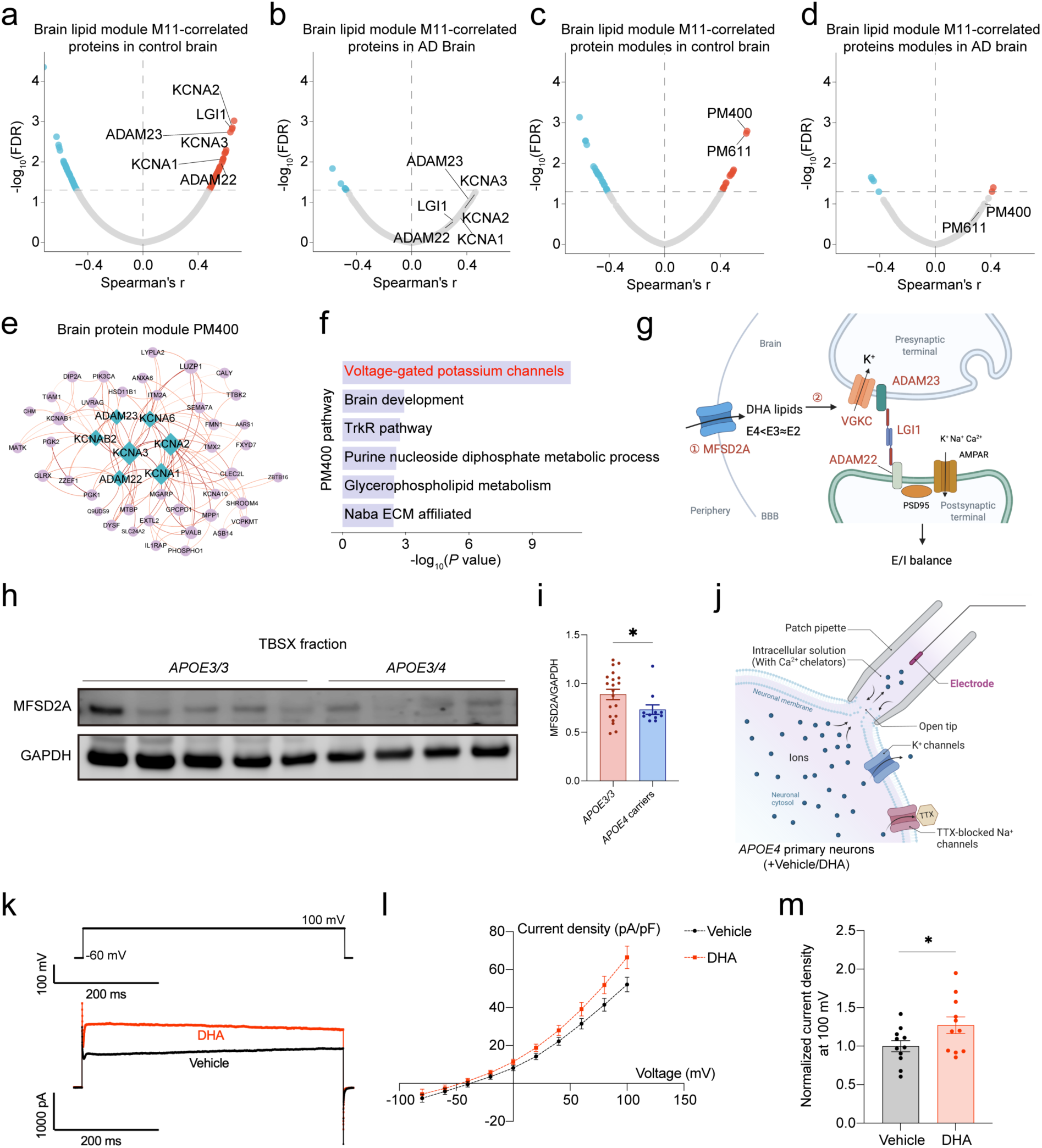
Cerebral DHA-containing lipids are associated with voltage-gated potassium channel complexes and neuronal excitability. **a-d**, Volcano plots of Spearman’s correlations (r, x-axis; -log_10_(FDR), y-axis) between brain lipid module M11 and individual proteins or protein module eigenvectors in control and AD brains, showing significant positive (red) and negative (blue) correlations. Gray dots represent non-significant correlations. **e**, Co-abundance network of brain protein module M400 (PM400), with the hub protein highlighted by a central blue diamond. **f**, Pathway enrichment analysis of PM400 proteins, highlighting voltage-gated potassium channel processes. **g**, Schematic of proposed peripheral-to-brain DHA-containing lipid transport via MFSD2A (1) and its association with neuronal potassium channel complexes and excitability (2); red proteins denote M11-associated proteins in control brains from **a**. **h-i**, Representative Western blots (**h**) and GAPDH-normalized quantification (**i**) of MFSD2A in the Triton X-100-soluble (TBSX) fraction of control human brains from *APOE3/3* (n = 20) and *APOE4* carriers (n = 11) used in this study. **j**, Schematic illustration of whole-cell patch-clamp recordings in primary cortical neurons from *APOE4*-TR mice treated with bovine serum albumin (BSA)-conjugated DHA or BSA vehicle. **k**, Representative voltage-step protocols (top) and current traces (bottom) for vehicle (black) and DHA (red) groups. Scale bars: 100 mV, 200 ms (top); 1,000 pA, 200 ms (bottom). **l-m**, Current density-voltage curves (**l**) and normalized current density at +100 mV (**m**) for vehicle and DHA groups. Data in **i**, **l**, and **m** represent mean ± s.e.m. (*, *P* < 0.05; two-tailed t-test in **i**; linear mixed-effects model with three independent experiments as a random effect for **m**).

### Cerebral DHA depletion in *APOE4* brains disrupts voltage-gated potassium channel networks and neuronal excitability

We next investigated the functional consequences of altered cerebral DHA homeostasis by integrating lipidomic and proteomic datasets separately within control and AD brains (Extended Data Fig. 4a-g). Spearman correlation analysis identified 112 proteins significantly correlated with the DHA-enriched brain lipid module br.M11 in neuropathologically unimpaired controls after false discovery rate (FDR) correction (Fig. 3a and Supplementary Table 4), compared with only 7 proteins in AD brains (Fig. 3b and Supplementary Table 4). Notably, voltage-gated potassium channel subunits, including KCNA1, KCNA2 and KCNA3, correlated positively with br.M11 in controls but not in AD brains (Fig. 3a-b), suggesting that loss of DHA-containing lipids may perturb neuronal membrane excitability in AD. To examine this coupling at the protein network level, we applied MEGENA to all 10,235 quantified proteins and identified protein module PM400, which correlated positively with br.M11 in controls (Fig. 3c and Supplementary Table 4) but not in AD brains (Fig. 3d and Supplementary Table 4). KCNA family members served as hub proteins within PM400 (Fig. 3e and Supplementary Table 5), which was strongly enriched for voltage-gated potassium channel pathways (Fig. 3f and Supplementary Table 5). Together, these findings reveal a tight functional coupling between cerebral DHA abundance and voltage-gated potassium channel networks in the healthy brain that breaks down in AD, pointing to altered neuronal excitability as a potential driver of neuronal vulnerability in *APOE4* carriers (Fig. 3g).

To functionally assess the impact of DHA on neuronal excitability, we performed whole-cell patch-clamp recordings in primary cortical neurons isolated from *APOE4*-TR mice. Neurons were treated with bovine serum albumin (BSA)-conjugated DHA or BSA alone prior to electrophysiological recording (Extended Data Fig. 4h). Notably, DHA supplementation significantly increased outward current density in the presence of tetrodotoxin (TTX) and intracellular calcium chelators, which block voltage-gated sodium channels and suppress calcium-dependent signaling, respectively (Fig. 3j-m). Consistent with prior evidence that DHA enhances potassium current density via voltage-gated potassium channel membrane recruitment, scaffold-mediated stabilization, and positive allosteric modulation^15^, our results show that DHA restores outward potassium currents in primary *APOE4* neurons while preserving native channel-scaffold interactions and endocytic machinery within an intact neuronal membrane environment. Together, these findings provide direct functional evidence that DHA regulates neuronal electrical activity through potassium channel-dependent mechanisms, linking cerebral DHA depletion to impaired neuronal homeostasis in AD.

Overall, our findings demonstrate that protein-lipid coupling is markedly weakened in AD brains relative to neuropathologically unimpaired controls. Importantly, reduced cerebral DHA abundance in *APOE4* carriers driven by impaired periphery-to-brain transport may induce early alterations in neuronal membrane conductance and excitability, thereby heightening neuronal vulnerability and susceptibility to AD pathogenesis.

### Accumulation of immature cardiolipins and altered remodeling signatures in *APOE4*-associated AD

We next performed differential lipid abundance analysis comparing AD and control brains within each *APOE* genotype across the 122 temporal cortex samples. This analysis revealed markedly more significantly elevated lipid species in *APOE4* carriers with AD than in *APOE3/3* homozygotes or *APOE2* carriers (Fig. 4a-c and Supplementary Table 6). Notably, these enriched lipid species were predominantly monounsaturated cardiolipins (CLs), indicating that altered CL composition and remodeling represent a prominent feature of AD-associated lipidomic dysregulation in *APOE4* carriers.

**Figure 4.**
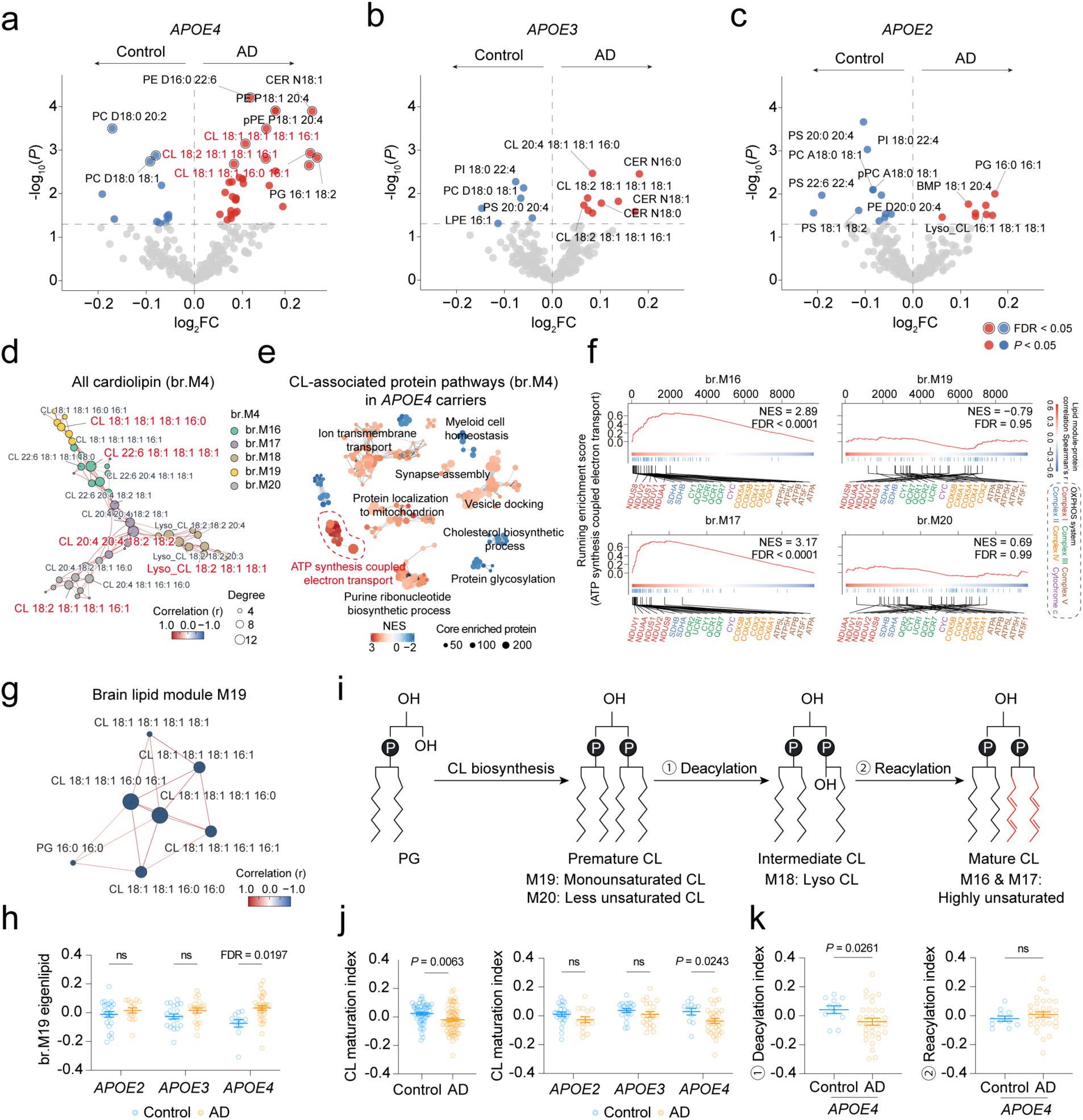
Accumulation of immature cardiolipins and altered remodeling signatures in *APOE4*-associated AD. **a-c**, Volcano plots of differentially abundant brain lipids between AD and control brains within *APOE4* (**a**), *APOE3* (**b**), and *APOE2* (**c**) groups (limma on covariate-adjusted residuals; Benjamini-Hochberg FDR). Significantly increased, decreased, and non-significant lipids are shown in red, blue, and grey, respectively. Black circles denote FDR-significant species, and FDR-significant cardiolipin species are annotated in red text. **d**, Co-abundance network of cardiolipin-associated parent brain lipid module br.M4 (submodules br.M16–br.M20), with submodule hub lipids labelled in red. **e**, Network of cardiolipin-associated protein pathways linked to br.M4 in *APOE4* carriers, colored by normalized enrichment score (NES) and sized by core enriched protein count. **f**, Gene set enrichment analysis (GSEA) plot for ATP synthesis-coupled electron transport, with proteins colored by oxidative phosphorylation (OXPHOS) subcomplex. **g**, Co-abundance network of module br.M19, with nodes representing lipids and edges colored by pairwise correlations. **h**, Module br.M19 eigenlipid levels across *APOE* genotypes and diagnoses. **i**, Schematic of cardiolipin remodeling and maturation. **j**, Cardiolipin maturation index (mean eigenlipid of br.M16-br.M18 minus br.M19-br.M20) comparing overall control versus AD brains (left) and genotype-stratified groups (right). **k**, Deacylation (mean br.M18 minus br.M19-br.M20) and reacylation (mean br.M16-br.M17 minus br.M18) indices in *APOE4* control and AD brains. Data in **h**, **j**, and **k** show mean ± s.e.m. Significance was determined via two-way ANOVA with Benjamini-Hochberg-adjusted estimated marginal mean contrasts (**h**), two-way ANOVA with Tukey’s test (**j**), or two-sided *t*-tests (**k**).

Within the brain lipidomic co-abundance network, MEGENA identified a CL-enriched parent module, br.M4, comprising submodules (br.M16, br.M17, br.M18, br.M19 and br.M20) that capture distinct stages of CL composition and remodeling (Fig. 4d). Among these, br.M19 and br.M20 were enriched in less-unsaturated, relatively immature CL species and exhibited significant AD-associated increases in *APOE4* carriers, but not in *APOE3/3* homozygotes or *APOE2* carriers (Fig. 4h and Extended Data Fig. 5a-d). In contrast, the remaining br.M4 submodules correspond to sequential stages of CL maturation: br.M18 is enriched in intermediate monolysocardiolipin (lyso-CL) species generated during diacylation-reacylation remodeling, whereas br.M16 and br.M17 are enriched in highly unsaturated, mature CL species (Fig. 4i) that are essential for mitochondrial cristae architecture, respiratory chain supercomplex organization and oxidative phosphorylation^16,17^. To quantify these remodeling shifts, we derived a CL maturation score from the relative abundance of mature and lyso-CL submodules (br.M16, br.M17 and br.M18) relative to immature CL submodules (br.M19 and br.M20), revealing a significantly lower CL maturation score (reflecting higher immature CL burden) in *APOE4* carriers with AD than in neuropathologically unimpaired controls, an effect absent in *APOE4* non-carriers (Fig. 4j). To determine whether this arrest reflected impaired deacylation or reacylation during CL remodeling (Fig. 4i), we computed relative deacylation and reacylation indices from the abundance ratios of immature CL, lyso-CL intermediates and mature CL species. *APOE4* carriers with AD exhibited a significantly reduced deacylation index, whereas the reacylation index remained unchanged (Fig. 4k). Together, these findings reveal an accumulation of immature CL species, including monounsaturated CL (Fig. 4g), driven by impaired deacylation-mediated remodeling in *APOE4* carriers with AD.

### Premature CL accumulation in *APOE4* carriers links to mitochondrial dysfunction and microglial inflammatory in AD

To investigate the functional implications of *APOE4*-associated cardiolipin alterations, we integrated lipidomic profiles with proteomic pathway enrichment analysis. In *APOE4* carriers, the CL-enriched parent module br.M4 correlated positively with ATP synthase-coupled electron transport and negatively with cholesterol biosynthesis, myeloid cell homeostasis and protein glycosylation (Fig. 4e and Supplementary Table 7). At the submodule level, mature CL (br.M16 and br.M17) and lyso-CL (br.M18) submodules correlated positively with mitochondrial pathways, including mitochondrial organization, mitochondrial gene expression, and electron transport, while correlating negatively with immune-related pathways (Extended Data Fig. 5e-g). Notably, gene set enrichment analysis (GSEA) demonstrated strong enrichment of oxidative phosphorylation (OXPHOS) complexes in the mature CL submodules br.M16 and br.M17 (normalized enrichment score [NES] = 2.89 and 3.17, respectively; FDR < 0.0001), whereas no significant enrichment was observed in the premature CL submodules br.M19 and br.M20 (Fig. 4f and Supplementary Table 7). Together, these findings indicate that the accumulation of immature or premature CL species in *APOE4* carriers is accompanied by an altered coupling between CL remodeling and mitochondrial bioenergetics during AD progression.

Integration with single-nucleus RNA-sequencing (snRNA-seq) data (Extended Data Fig. 6a) further revealed that the premature cardiolipin submodules br.M19 and br.M20 exhibited the largest number of associated genes in microglia (Fig. 5a and Supplementary Table 8), accompanied by upregulation of microglial inflammatory genes and pathways in *APOE4* carriers (Fig. 5b-c and Supplementary Table 8) and downregulation of genes expressing molecules related to mitochondrial functions (Fig. 5b-c and Extended Data Fig. 6b). Together, these findings link altered CL remodeling to microglial inflammatory activation in *APOE4*-associated AD.

**Figure 5.**
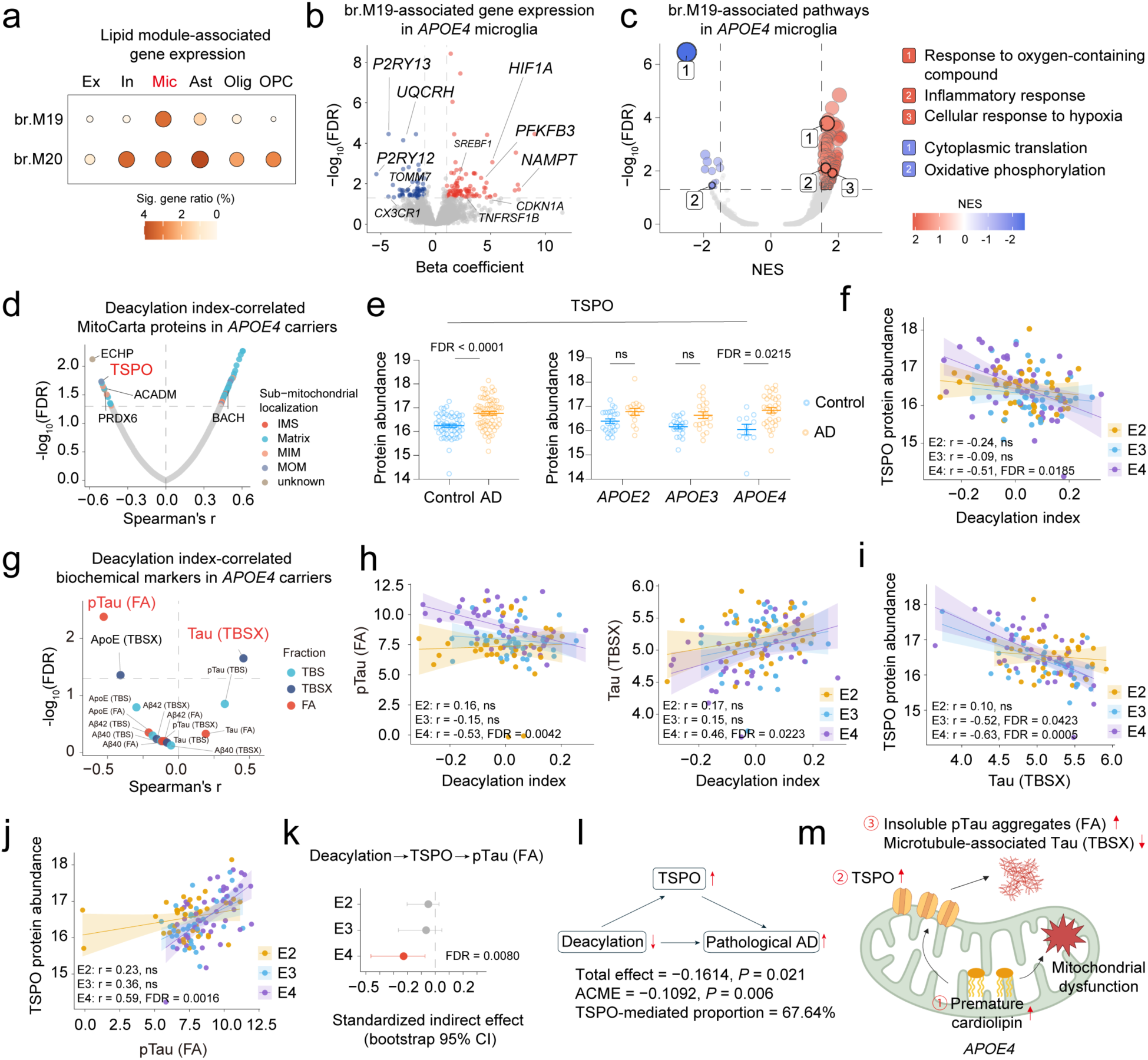
Immature cardiolipin accumulation in *APOE4* carriers is linked to microglial transcriptional alterations and TSPO-associated tau pathology. **a,** Dot plot of the proportion of genes significantly associated with brain lipid modules br.M19 and br.M20 across brain cell types in *APOE4* carriers (NEBULA negative binomial mixed-effects models on genes expressed in greater than 10% of nuclei; Benjamini-Hochberg FDR correction). **b-c**, Volcano plot (**b**) and gene set enrichment analysis (GSEA; **c**) of br.M19-associated transcriptional changes in *APOE4* microglia. **d**, Volcano plot of associations between the cardiolipin deacylation index and MitoCarta mitochondrial proteins in *APOE4* carriers, colored by submitochondrial localization with lipid metabolism proteins labelled. **e**, Covariate-adjusted TSPO abundance in control versus AD brains overall (left) and by *APOE* genotype (right; limma with proteome-wide FDR correction). **f**, Genotype-stratified associations between TSPO abundance and the cardiolipin deacylation index. **g**, Volcano plot of biochemical markers associated with the cardiolipin deacylation index in *APOE4* carriers, colored by extraction fraction. **h**, Associations of the cardiolipin deacylation index with formic acid (FA)-soluble pTau (left) and Triton X-100-soluble (TBSX) total tau (right). **i-j**, Associations of TSPO abundance with TBSX total tau (**i**) and FA pTau (**j**). **k-l**, Mediation analyses evaluating TSPO as a mediator linking the cardiolipin deacylation index to FA pTau across genotypes (**k**) and to AD diagnosis (**l**; 2,000 nonparametric bootstrap resamples; Benjamini-Hochberg adjustment). **m**, Proposed model linking immature cardiolipin accumulation in *APOE4* carriers to elevated TSPO, insoluble pTau aggregation, and reduced microtubule-associated tau. Data in **e** show mean ± s.e.m. Correlations in **f** and **h-j** used Spearman’s rank test with FDR correction.

In parallel, we integrated the cardiolipin deacylation index and CL lipidomic profiles with MitoCarta^18^-annotated mitochondrial proteomic data to examine the relationship between impaired CL remodeling and mitochondrial protein alterations in *APOE4* carriers with AD. Notably, the outer mitochondrial membrane protein translocator protein (TSPO), implicated in microglial metabolism and neuroinflammatory responses^19^, correlated inversely with the CL deacylation index specifically in *APOE4* carriers with AD (Fig. 5d and Supplementary Table 9). Furthermore, TSPO protein abundance increased significantly with AD progression in *APOE4* carriers, whereas no significant change was observed in *APOE3/3* homozygotes or *APOE2* carriers (Fig. 5e). Together, these results link impaired CL maturation to elevated TSPO abundance in *APOE4*-associated AD (Fig. 5f).

We next examined the relationship between CL lipidomic alterations and biochemical measures of AD neuropathology across the brain cohort (Fig. 5g, Extended Data Fig. 7, and Supplementary Table 9). The CL deacylation index correlated negatively with formic acid-soluble (insoluble) phosphorylated tau (pTau [FA]) and positively with detergent-soluble tau (Tau [TBSX]) levels specifically in *APOE4* carriers, whereas no significant correlations were observed in *APOE3/3* homozygotes or *APOE2* carriers (Fig. 5h). Furthermore, TSPO protein abundance correlated negatively with Tau (TBSX) and positively with pTau (FA) levels specifically in *APOE4* carriers (Fig. 5i-j). Causal mediation analysis revealed a significant indirect effect of TSPO mediating the relationship between the CL deacylation index and insoluble pTau and AD neuropathology in *APOE4* carriers, an effect absent in *APOE3/3* homozygotes and *APOE2* carriers (Fig. 5k-l and Extended Data Fig. 6c-d). Together, these findings link *APOE4*-associated CL remodeling defects to mitochondrial dysfunction, microglial inflammatory activation and tau pathology, pointing to a mechanistic convergence of mitochondrial lipid dysregulation and neuroinflammation in AD (Fig. 5m).

### Reconstituted apoE lipid discs promote lipid efflux and ameliorate AD pathology through microglial reprogramming in amyloid-bearing mice

Astrocyte-derived apoE is secreted as nascent, lipid-poor particles that acquire lipids via cellular efflux to sustain cerebral lipid transport and homeostasis. Harnessing this intrinsic lipid-accepting capacity, we engineered recombinant apoE lipid discs to restore cellular lipid homeostasis across *in vitro* and *in vivo* models, aiming to establish a translational therapeutic strategy for AD.

To test whether enhancing lipid exchange can modify AD pathology, we generated apoE lipid discs by incubating recombinant apoE with 1-palmitoyl-2-oleoyl-*sn*-glycero-3-phosphocholine (POPC), followed by dialysis to remove the detergent used for lipid assembly, as previously described^20^. Transmission electron microscopy (TEM; Fig. 6a and Extended Data Fig. 8a), cryogenic electron microscopy (cryo-EM; Extended Data Fig. 8b), and native PAGE (Extended Data Fig. 8d) revealed disc-like particle morphology with approximately 10-16 nm in diameter, matching the size range of high-density lipoprotein (HDL)-like particles in cerebrospinal fluid (CSF; Fig. 6b and Extended Data Fig. 8c). We next evaluated the lipid-accepting capacity of apoE3 lipid discs (E3 lipid discs) and apoE4 lipid discs (E4 lipid discs) in a cholesterol efflux assay using THP-1-derived macrophages (Fig. 6c). Both E3 lipid discs and E4 lipid discs significantly increased cholesterol efflux relative to lipid-free recombinant apoE alone, with no significant difference between isoforms (Fig. 6d). This absence of isoform divergence may reflect the uniform composition of the reconstituted particles, which does not fully capture the dynamic lipidation, oligomerization or *in vivo* transport kinetics of endogenous apoE.

**Figure 6.**
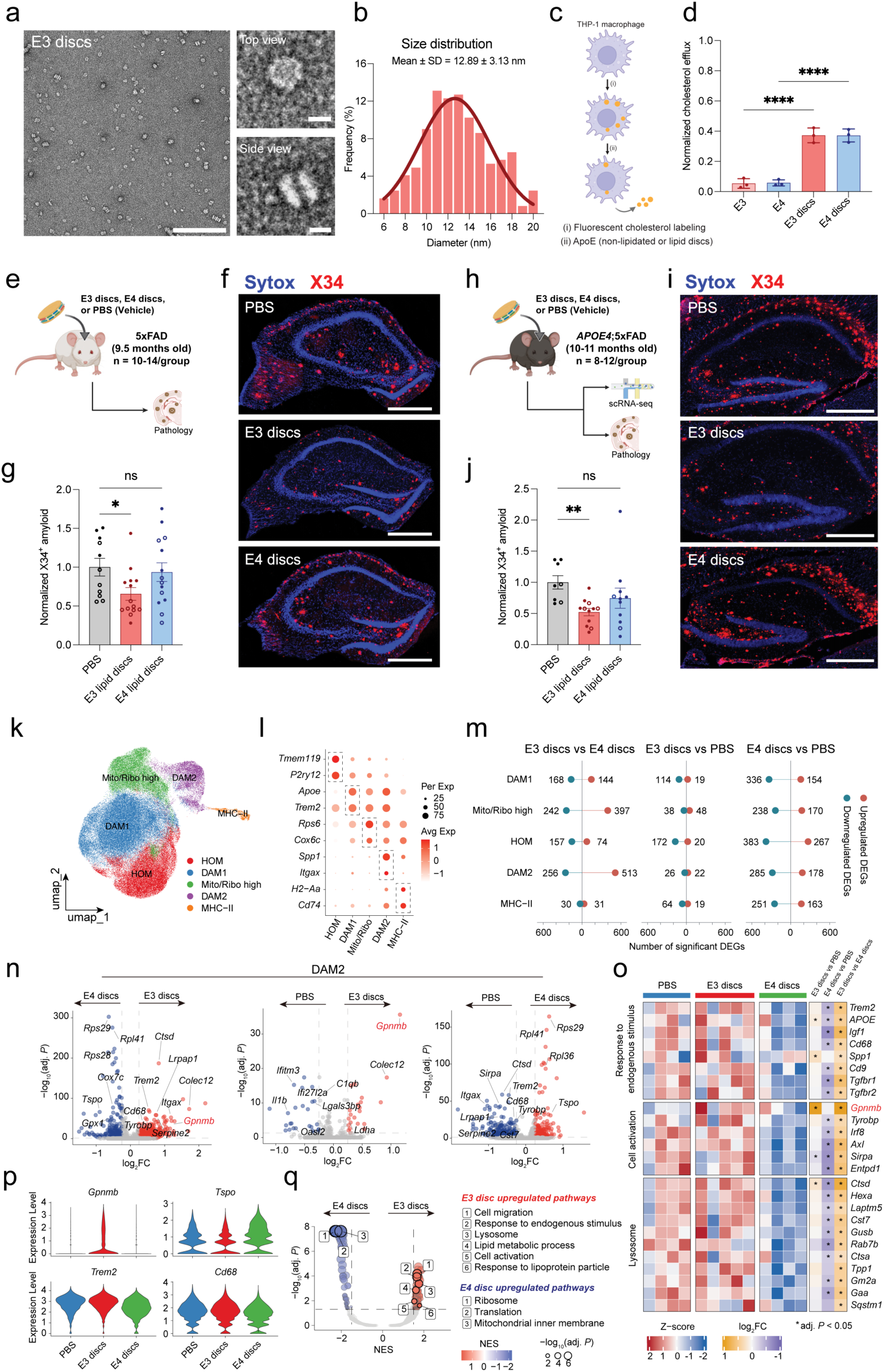
ApoE3 lipid discs promote lipid efflux, ameliorate amyloid pathology, and modulate microglial responses in amyloid-bearing mice. **a-b**, Representative transmission electron microscopy (TEM) images (**a**; scale bar, 200 nm; insets show top and side views, scale bars, 10 nm) and size distribution (**b**, n = 244) of recombinant apoE3 lipid discs. **c-d**, Schematic (**c**) and normalized cholesterol efflux (**d**, n = 3 per group) in THP-1 macrophages treated with non-lipidated apoE3/apoE4 or their respective lipid discs. **e-g**, Experimental schematic (**e**), representative hippocampal images of X34-positive amyloid plaques (red) and Sytox-stained nuclei (blue; **f**; scale bar, 500 μm), and plaque burden quantification (**g**) in 9.5-month-old 5xFAD mice receiving intracerebroventricular (ICV) PBS, apoE3 discs, or apoE4 discs. **h-j**, Experimental schematic (**h**), representative hippocampal images (**i**; scale bar, 500 μm), and X34-positive plaque quantification (**j**) in 10-11-month-old *APOE4*;5xFAD mice treated with ICV PBS, apoE3 discs, or apoE4 discs. In **g** and **j**, open and filled circles indicate male and female mice, respectively. **k-l**, Uniform Manifold Approximation and Projection (UMAP; **k**) and marker gene dot plot (**l**) of single-cell RNA sequencing microglial subclusters in amyloid-bearing mice. **m**, Number of differentially expressed genes (DEGs; |average log fold change| greater than 0.25, adjusted *P* less than 0.05) across microglial subclusters between treatment groups. **n**, Volcano plots of DEGs in disease-associated microglia 2 (DAM2) for the comparisons in **m**. **o**, Heatmap of pathway-associated DEGs across biological replicates. **p**, Violin plots of *Gpnmb*, *Tspo*, *Trem2*, and *Cd68* expression in DAM2 microglia. **q**, Volcano plot of gene set enrichment analysis (GSEA) pathways comparing apoE3 and apoE4 disc treatments. Data in **d**, **g**, and **j** show mean ± s.e.m. (ordinary one-way ANOVA in **d**; Welch’s ANOVA in **g** and **j**; *, *P* < 0.05; **, *P* < 0.01; ****; *P* < 0.0001; ns, not significant).

We next evaluated their effects on amyloid pathology following intracerebroventricular (ICV) administration in 9.5-month-old 5**×**FAD mice (Fig. 6e). Notably, E3 lipid discs significantly reduced X-34-positive (X34^+^) amyloid plaque burden compared with vehicle-treated controls, whereas E4 lipid discs did not produce a comparable reduction (Fig. 6f-g). To further investigate the translational implications of lipid modulation in an *APOE4* background, we administered apoE lipid discs to an independent cohort of 10-11-month-old amyloid-bearing *APOE4*;5**×**FAD mice (Fig. 6h). Consistent with our findings in 5**×**FAD mice, E3 lipid discs significantly decreased X34^+^ amyloid plaque burden, whereas E4 lipid discs did not show a comparable effect (Fig. 6i-j). Oil Red O staining further revealed reduced cerebral neutral lipid accumulation after E3 lipid disc treatment (Extended Data Fig. 8e-g), indicating improved lipid handling.

To investigate the cellular responses underlying these effects, we performed single-cell RNA sequencing (scRNA-seq) on cortical brain tissue (Extended Data Fig. 8h-k). Treatment with E3 lipid discs induced pronounced transcriptional shifts in Stage-2 disease-associated microglia (DAM2), including increased expression of lysosomal and phagocytosis-associated genes such as *Ctsd* and *Gpnmb* (Fig. 6k-n, Fig. 6p, Extended Data Fig. 8l, and Supplementary Table 10). These genes encode cathepsin D, a lysosomal protease involved in protein degradation, and glycoprotein non-metastatic melanoma protein B (GPNMB), a lysosome-associated protein implicated in microglial activation, lipid metabolism, and phagocytic responses^21,22^. Together, these transcriptional changes point to heightened lysosomal and phagolysosomal activity accompanying E3 lipid disc-driven microglial migration and activation (Fig. 6o, Fig. 6q, and Supplementary Table 10). By contrast, E4 lipid disc administration preferentially enriched pathways linked to the mitochondrial inner membrane, highlighting distinct cellular responses to E3 and apoE4 lipid discs (Fig. 6q). Collectively, these findings indicate that enhancing lipid efflux via E3 lipid discs can promote a phagolysosomally active DAM2 microglial state, improving lipid handling, and potentially contributing to reduced amyloid plaque burden.

## Discussion

Our study reveals distinct *APOE4*-associated, stage-dependent alterations in cerebral lipid homeostasis that may heighten vulnerability to AD and accelerate AD progression. By integrating human brain lipidomics with molecular and functional analyses, our findings define key links connecting lipid dysregulation to neuronal excitability, mitochondrial homeostasis, neuroinflammation, and tau pathology across disease stages. Importantly, our studies using apoE3 lipid discs show that targeted lipid modulation can reduce amyloid pathology *in vivo*, accompanied by enhanced microglial lysosomal and phagocytic pathways, providing preclinical proof of concept for therapeutically targeting cerebral lipid homeostasis in AD.

DHA is enriched in neuronal membranes and supports synaptic function and neuronal homeostasis^13^. Since the brain has limited capacity to synthesize DHA *de novo*, cerebral DHA homeostasis depends substantially on uptake from the circulation. Circulating DHA can enter the brain in unesterified form or esterified to LPC-DHA, with the latter transported across the BBB by MFSD2A^14^. Beyond BBB transport, cerebral DHA availability is shaped by cellular incorporation and retention, processes involving acyl-CoA synthetase long-chain family member 6 (ACSL6)^23^. Prior studies have reported *APOE4*-associated differences in brain DHA uptake and responses to supplementation^24,25^, whereas positron emission tomography (PET) imaging and clinical supplementation trials point to more nuanced genotype-dependent effects^26,27^. Crucially, our findings demonstrate reduced cerebral DHA-containing lipids in *APOE4* carriers before AD onset, implicating altered endothelial lipid handling as a contributing mechanism. Together, these observations indicate that impaired cerebral DHA delivery or retention may heighten early neuronal vulnerability and susceptibility to AD pathology in *APOE4* carriers.

Our integrated lipidomic and proteomic analyses also point to a functional link between cerebral DHA homeostasis and neuronal excitability, with DHA-enriched lipid modules correlating positively with voltage-gated potassium channel subunits, including KCNA1, KCNA2, and KCNA3, in control brains. These channels are central regulators of resting membrane potential, action potential repolarization, and firing excitability. Indeed, complementary patch-clamp recordings showed that DHA increases outward membrane currents in *APOE4* primary neurons, providing direct functional evidence that DHA modulates neuronal electrical activity. Although the exact channel subtypes and gating mechanisms warrant further resolution, these results indicate that diminished cerebral DHA availability can perturb neuronal membrane excitability, potentially contributing to *APOE4*-associated neuronal vulnerability and susceptibility to AD pathology.

Cardiolipin is essential for mitochondrial cristae organization and respiratory chain function^16,28^. Prior studies have linked altered cardiolipin composition to mitochondrial dysfunction in AD models^29^ and demonstrated impaired neuronal bioenergetics associated with *APOE4*^30,31^. Here, we identified an accumulation of immature cardiolipin species in *APOE4* carriers with AD, accompanied by reduced cardiolipin maturation and deacylation indices. These findings point to defective cardiolipin remodeling rather than a uniform change in total cardiolipin abundance. Notably, mature cardiolipin modules correlated strongly with oxidative phosphorylation and electron transport pathways, underscoring the functional importance of cardiolipin acyl-chain composition for mitochondrial bioenergetics. Consistent with the broader importance of mitochondrial lipid homeostasis, our previous studies have shown that ATP-binding cassette subfamily A member 7 (*ABCA7*) deficiency in human iPSC-derived cortical organoid and cellular models leads to accumulation of monounsaturated cardiolipin, impair mitochondrial respiration and morphology, and compromise neuronal function^32^. Together, these results implicate altered cardiolipin remodeling due to lipid accumulation as a contributor to mitochondrial vulnerability in *APOE4*-associated AD.

Our findings further suggest that altered cardiolipin remodeling is linked to microglial dysregulation and tau pathology in *APOE4*-associated AD. Prior studies have implicated apoE isoform-dependent microglial responses in tau pathology and neurodegeneration, with particularly pronounced effects in *APOE4* carriers^33,34^. Here, relatively immature cardiolipin species were preferentially associated with microglial inflammatory signatures, pointing to an interplay between mitochondrial lipid remodeling and disease-associated microglial states. Notably, translocator protein (TSPO), a mitochondrial protein implicated in microglial energy metabolism and phagocytosis^19^, was elevated in *APOE4* carriers with AD and correlated inversely with the cardiolipin deacylation index while correlating positively with insoluble phosphorylated tau. Together, these observations indicate that defective cardiolipin remodeling may constitute a metabolic component of *APOE4*-associated neuroimmune dysregulation linked to tau pathology.

Our apoE lipid-disc studies provide further evidence that modulating cerebral lipid homeostasis can attenuate amyloid pathology and reshape microglial responses. Treatment with apoE3 lipid discs reduced cerebral lipid accumulation and amyloid plaque burden, accompanied by microglial reprogramming toward a more phagocytic state, whereas apoE4 lipid discs did not produce comparable effects. Prior studies have established key roles for triggering receptor expressed on myeloid cells 2 (TREM2) in microglial lipid metabolism and disease-associated microglial responses^35,36^, while *APOE4* has been linked to lipid droplet or neutral lipid accumulation and microglial dysfunction in AD^9^. ApoE3 lipid discs may facilitate the efflux of excess cellular lipids, thereby restoring microglial lipid homeostasis and promoting amyloid clearance. Defining the mechanisms driving these isoform-dependent effects will help guide therapeutic strategies aimed at restoring lipid homeostasis and microglial function in AD.

Several limitations and avenues for future study warrant consideration. First, the cross-sectional human analyses and use of independent brain and plasma cohorts constrain causal and temporal inference across disease stages. Although comparable lipidomic datasets from *APOE* genotype-balanced postmortem brains are currently limited, validating key findings in independent cohorts will further strengthen our main conclusions. Second, despite our observation of reduced levels of the DHA transporter MFSD2A in *APOE4* brains, future work is needed to define the precise molecular and cellular mechanisms involved, including potential endolysosomal trafficking defects in *APOE4*-expressing cells already documented in neurons^37^. Third, the molecular mechanisms underlying DHA-dependent changes in neuronal membrane conductance and cardiolipin-TSPO-tau relationships in *APOE4* brains remain to be established. Finally, further studies are needed to define the mechanisms of action, durability, viable delivery routes, and translational potential of apoE lipid-disc interventions.

Collectively, our findings reveal distinct *APOE4*-associated disturbances in cerebral lipid homeostasis linked to neuronal and microglial pathways across disease stages. By connecting human lipidomic alterations with functional and therapeutic studies, this work provides a framework for understanding how lipid dyshomeostasis contributes to *APOE4*-associated AD vulnerability and supports further exploration of lipid-modulating therapeutic strategies.

## Methods

### Human neuropathological assessment

Frozen postmortem brain tissues were obtained from the Mayo Clinic Brain Bank for neurodegenerative diseases as previously described^11,38^. All 122 brains were from non-Hispanic White donors who had been examined for AD neuropathology, including Braak neurofibrillary tangle stage and neuritic plaque burden, as well as other neurodegenerative diseases, including Lewy body disease, TDP-43 proteinopathies, and primary tauopathies. To avoid potential confounding effects of other neurodegenerative pathologies on our analysis, brains with Lewy body disease, TDP-43 proteinopathies, or primary tauopathies were excluded. *APOE* genotyping was performed on brain samples using mass spectrometry, as previously described^39^, to determine *APOE* allele status (*ε2*, *ε3*, and *ε4*). All neuropathological examinations were conducted according to standardized protocols approved by the Mayo Clinic Institutional Review Board as previously described^40^.

### Postmortem human brain samples preparation and brain lipidomics

Postmortem human temporal cortex tissues were dissected and weighed, with aliquots of tissue allocated for lipidomic profiling. Lipid molecular species were profiled using multidimensional mass spectrometry-based shotgun lipidomics (MDMS-SL), as previously described^10^. Briefly, powdered brain tissues were homogenized in 0.1× phosphate-buffered saline (PBS), and total protein content was determined using a bicinchoninic acid (BCA) assay. Lipids were extracted from protein-normalized tissue homogenates using a modified Bligh–Dyer method in the presence of lipid class-specific internal standards. Mass spectrometric analyses were performed on triple-quadrupole and Orbitrap mass spectrometers (Thermo Fisher Scientific, Waltham, MA, USA) equipped with a NanoMate electrospray ionization system (Advion, Ithaca, NY, USA) and operated using Xcalibur software. Lipid identification and quantification were performed using a customized data processing pipeline incorporating peak selection, baseline correction, ion intensity comparison, and ^13^C isotopic correction, as previously established^10^.

### Human brain lipidomic data preprocessing

Lipid concentrations (pmol/mg protein) were log10-transformed prior to downstream analyses. Batch effects were corrected using the ComBat function implemented in the R package *sva*. To account for potential confounding effects, the abundance of each lipid species was further adjusted for age, sex, postmortem interval (PMI), and the 727/791 ion intensity ratio using linear regression. The 727/791 ion intensity ratio means the ratio of m/z 726.4 (18:1/18:1 plasmenylethanolamine, enriched in white matter) to m/z 790.4 (18:0/22:6 diacyl-phosphatidylethanolamine, enriched in grey matter), which accounts for differences in gray and white matter composition^10^. The resulting residuals were used for downstream lipid co-abundance network analysis.

### Lipid co-abundance network analysis

Lipid co-abundance networks were constructed using Multiscale Embedded Gene Co-expression Network Analysis (MEGENA)^12^. Briefly, significantly correlated lipid pairs (FDR < 0.05) were provided as input to MEGENA, which embedded their co-abundance relationships onto the surface of a three-dimensional sphere to generate a planar filtered network (PFN) without intersecting edges. Unsupervised multiscale clustering of the PFN was subsequently performed to identify lipid co-abundance modules. These modules were hierarchically organized, with smaller, more compact child modules nested within larger parent modules, reflecting the multiscale architecture of the lipid co-abundance network.

To characterize the features of lipid modules, each lipid species was annotated according to its lipid class and the maximum number of double bonds in an individual acyl chain. Overrepresentation of these features within each module was evaluated using hypergeometric tests, with all lipids included in the network analysis serving as the background. Enrichment was considered significant at FDR < 0.05. The most significantly enriched lipid class and acyl-chain unsaturation category were selected to represent the biochemical and structural signatures of each module.

For each lipid module, a module eigenlipid (ML), defined as the first principal component of the lipid abundance profiles within the module, was calculated using the moduleEigengenes function in the R package *WGCNA*. Differences in MEs were assessed using two-way analysis of variance (ANOVA), with *APOE* genotype, neuropathological diagnosis, and their interaction as explanatory variables. Estimated marginal means were computed using the R package *emmeans*^41^ to assess (1) overall AD-associated changes with equal weighting across *APOE* genotype groups, (2) AD-associated changes within each genotype group, and (3) genotype-associated differences within each diagnostic group. For each comparison, *P* values were adjusted across lipid modules using the Benjamini–Hochberg method.

### Differential lipid abundance analysis

Differential lipid abundance analysis was performed using the R package limma on the residual matrix obtained from the aforementioned covariate adjustment. The model was fitted across six groups (E2-Normal, E3-Normal, E4-Normal, E2-AD, E3-AD, and E4-AD). Pairwise contrasts were constructed to assess genotype-associated differences within each diagnostic group and AD-associated lipid alterations within each *APOE* genotype group.

To assess the influence of AD-related biochemical changes on differential lipid abundance, these analyses were repeated with additional adjustment for individual biochemical measures (Aβ40, Aβ42, apoE, total tau, and phosphorylated tau) from the TBS, TBSX, and formic acid (FA) fractions. Each biochemical measure was log-transformed and individually included as an additional covariate in the linear regression prior to differential analysis. *P* values were adjusted for multiple testing using the Benjamini–Hochberg method.

### Integrative analysis of human brain proteomic and lipidomic data

Human brain quantitative proteomic profiling and analysis were performed as previously described^42,43^; detailed methods are provided in the Supplementary Information. To assess the cooperativity between the brain proteome and lipidome, we performed Spearman rank correlation analysis using matched temporal cortex samples from the Mayo cohort. Module scores were calculated using WGCNA by extracting the first principal component for each lipid and protein module. Correlation analyses were conducted at three levels: module-to-module, module-to-molecule, and molecule-to-molecule. Analyses were performed separately in the full cohort and in subgroups stratified by diagnosis (AD vs. control), *APOE* genotype, and diagnosis × APOE genotype combinations. All *P* values were adjusted for multiple testing using the Benjamini–Hochberg FDR method. For gene set enrichment analysis and mediation analysis, please refer to Supplementary Information.

### Integrative analysis of human brain lipidomics and single-nucleus transcriptomics

Quality control, dimensionality reduction, clustering, and cell type annotation of single-nucleus RNA sequencing (snRNA-seq) data were performed as previously described (Li et al., 2025). To identify cell type-specific transcriptional signatures associated with lipid co-abundance modules, we integrated lipidomic and snRNA-seq data from matched individuals. Associations between gene expression and module eigenlipids were assessed separately within each cell type and *APOE* genotype group using negative binomial mixed-effects models implemented in the R package *NEBULA*^44^, following equation below:

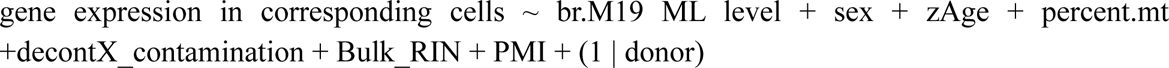

Only genes expressed in more than 10% of nuclei within the corresponding cell type were included in the analysis. MLs were included as continuous predictors, with sex, age, mitochondrial transcript percentage, estimated ambient RNA contamination, RNA integrity number (RIN), and PMI as covariates. Subject-level random effects were included to account for within-individual correlations, and total transcript counts per nucleus were used as library size offsets. A positive logFC (> 0) of gene expression in corresponding cell type means higher expression as the predictor increases, while a negative logFC (< 0) means lower expression. Zero means no change. For each lipid module–cell type–*APOE* genotype combination, *P* values were adjusted across genes using the Benjamini–Hochberg method, with an FDR < 0.05 considered statistically significant.

### Lipid extraction from human plasma

We used deidentified datasets and plasma samples from Alzheimer’s Disease Research Center, Mayo Clinic Study of Aging, and Mayo Clinic Blood Bank. All participants signed informed and repository consent. Lipids were extracted from 50 µL of plasma using a two-phase extraction method, as previously described^45^. Briefly, 375 µL of methanol was added to plasma samples in glass tubes with Teflon-lined caps, followed by vortex mixing. Subsequently, 1.25 mL of methyl tert-butyl ether (MTBE) was added, and the mixture was incubated for 1 h at room temperature with shaking. Phase separation was induced by adding 312.5 µL of LC-MS-grade water. After incubation for 10 min at room temperature, samples were centrifuged at 1,000 × g for 10 min. The upper organic phase was collected, and the lower phase was re-extracted with 125 µL of MTBE/methanol/water (10:3:2.5 v/v/v). The upper phase was collected again, and the combined organic phases were dried under a stream of nitrogen gas. The dried lipid extracts were stored at −80°C until further analysis. For lipidomics analysis of plasma samples, please refer to Supplementary Information.

### Quantification of AD-related proteins from brain lysates

For the preparation of brain lysates for biochemical analysis, please refer to Supplementary Information. Amounts of Aβ40, Aβ42, apoE, total tau, and pTau181 in the TBS-, TBSX-, and FA-soluble fractions were quantified by enzyme-linked immunosorbent assay (ELISA). Aβ40 and Aβ42 were measured using in-house sandwich ELISAs, as previously described^46^. Briefly, Aβ40-specific (13.1.1) or Aβ42-specific (2.1.3) monoclonal antibodies were used as capture antibodies, and horseradish peroxidase (HRP)-conjugated monoclonal Ab5 (Ab5-HRP) was used for detection. ApoE levels were quantified by sandwich ELISA using a polyclonal anti-apoE antibody (AB947, Millipore) as the capture antibody and a biotin-conjugated polyclonal anti-apoE antibody (K74180B, Meridian Life Sciences) as the detection antibody, followed by incubation with an HRP-streptavidin conjugate to detect the biotinylated antibody^47^. Total tau was measured using monoclonal HT7 (Thermo Fisher Scientific) and biotin-conjugated monoclonal BT2 (Thermo Fisher Scientific) as capture and detection antibodies, respectively, followed by HRP-streptavidin incubation^47^. Color development in the in-house ELISAs was initiated by adding 3,3′,5,5′-tetramethylbenzidine (TMB) substrate and stopped with 1 M sulfuric acid. Absorbance was measured at 450 nm using a Synergy HT microplate reader (BioTek), and protein concentrations were calculated from the respective standard curves. pTau181 was quantified using a commercial ELISA kit (Thermo Fisher Scientific) according to the manufacturer’s instructions. All ELISA measurements were normalized to total protein concentration, determined using the Pierce Detergent-Compatible Bradford Assay Kit (Thermo Fisher Scientific). Due to assay sensitivity limitations, analyte levels in <15% of brain lysate samples were below the detection limits of the respective ELISAs. For quantification of MFSD2A, please refer to Supplementary Information.

### Animals

All mice (*APOE*-TR, 5xFAD, and *APOE4*;5xFAD) were sourced and housed in the HKUST Laboratory Animal Facility. All animal procedures were approved by the HKUST Animal Ethics Committee. Mice were housed in groups of up to five per cage under a 12-h light/dark cycle in a pathogen-free, climate-controlled environment, with ad libitum access to food and water. Both male and female mice were used in the experiments and randomly assigned to experimental groups. Sample sizes were determined primarily based on experience with similar experiments.

### Lipid extraction from mouse brain tissues

Lipids were extracted from approximately 30 mg of frozen tissues using a modified version of the Bligh and Dyer’s method as described previously^48–50^. Briefly, tissues were homogenized in 900 µL of chloroform: methanol: Milli-Q H_2_O (3:6:1) (v/v/v). The homogenate was then incubated at 1500 rpm for 30 min at 4℃. At the end of the incubation, 350 µL of deionized water and 300 µL of chloroform were added to induce phase separation. The samples were then centrifuged and the lower organic phase containing lipids was extracted into a clean tube. Lipid extraction was repeated once by adding 500 µL of chloroform to the remaining aqueous phase, and the lipid extracts were pooled into a single tube and dried in the SpeedVac under OH mode. Samples were stored at -80℃ until further analysis. For lipidomics analysis of mouse brain samples, please refer to Supplementary Information.

### Whole-cell patch-clamp assays

For the preparation of primary neurons for whole-cell patch-clamp assays, please refer to Supplementary Information. Recordings were performed at room temperature. The external bath solution contained (in mM): 140 NaCl, 2.5 KCl, 10 HEPES, 0.9 MgCl_2_, 33 glucose, and 0.001 tetrodotoxin (TTX), adjusted to pH 7.3 (∼300 mOsm). The internal pipette solution contained (in mM): 50 K-gluconate, 20 EGTA, 40 HEPES, 1 MgCl_2_, 2 ATP, and 0.5 GTP, adjusted to pH 7.3 (∼300 mOsm). Recording pipettes were pulled from borosilicate glass capillaries (1B150-4; World Precision Instruments) and fire-polished using a DMZ-Universal Puller (Zeitz-Instruments) to a final resistance of 9–10 MΩ. Whole-cell currents were recorded using an Axopatch 200B amplifier and Axon™ Digidata® 1550B with Clampex 10.7 software (Molecular Devices). Series resistance was compensated by approximately 50%; compensation was maintained throughout recordings where possible. Signals were sampled at 10 kHz, and low-pass filtered at 2 kHz. Voltages were not corrected for a liquid junction potential (LJP). Data were analyzed offline using Clampfit 10.7 (Molecular Devices). For the whole-cell recording, the cell membrane potential was held at -60 mV for 200 ms before and after the voltage steps, and in between was stepped from -80 mV to 100 mV in 20 mV increments, with each step maintained for 500 ms.

### ApoE lipid disc preparation

ApoE lipid discs were assembled as previously published^20^. Briefly, POPC (1-palmitoyl-2-oleoyl-glycero-3-phosphocholine; Avanti) dissolved in chloroform was transferred to a glass vial. The solvent was evaporated under a stream of nitrogen, followed by overnight drying under reduced pressure. The resulting lipid film was resuspended in buffer containing 2% (w/v) sodium cholate. Resuspended POPC was combined with purified apoE (please refer to Supplementary Information for apoE expression and purification) in denaturing buffer to achieve a final protein concentration of 0.25-3.0 mg/mL and an apoE:POPC molar ratio of 1:95-1:125. The mixtures were thoroughly mixed by pipetting and incubated on ice for 1 h. The mixtures were subsequently transferred to dialysis devices and dialyzed against a greater than 250-fold excess of PBS at 4°C to remove guanidine hydrochloride and sodium cholate. After at least 2 h, the dialysis buffer was replaced with fresh PBS containing polystyrene adsorbent resin (0.25-2% of the dialysate volume) to facilitate detergent removal. Dialysis was continued for at least 22 h in total. Following dialysis, the samples were retrieved and concentrated to less than 20% of their original volume using centrifugal spin concentrators at 4°C, then diluted back to their original volumes with PBS and mixed thoroughly. This buffer-exchange procedure was repeated twice. Finally, the samples were concentrated to 1-15 mg/mL, passed through a sterile 0.22-μm syringe filter in a biosafety cabinet, and stored at −80°C until use. For apoE lipid disc characterization and cholesterol efflux assay, please refer to Supplementary Information.

### Administration of apoE lipid discs to amyloid-bearing mice

ApoE lipid discs (18 mg/mL) were administered to amyloid-bearing mice, including 9.5-month-old 5×FAD mice and 10-11-month-old *APOE4*;5×FAD mice. To control for paternal effects^51^, all mice were sired by 5×FAD heterozygous males (5×FAD^+/-^). ApoE lipid discs (2 μL) were delivered via stereotactic injection into the lateral ventricles at an infusion rate of 500 nL/min, using coordinates relative to bregma (anterior-posterior, +0.01 mm; medial-lateral, ±0.84 mm; dorsal-ventral, -2.47 mm). Following injection, the needle was left in place for 5 min before withdrawal to minimize backflow. Mice were subsequently placed on a heating pad for 30-60 min to facilitate postoperative recovery and minimize mortality. Animals were sacrificed 24 h post-injection, and tissues were collected for subsequent pathological and multi-omics analyses.

### Histological analysis of mouse brains

Mice were deeply anesthetized and transcardially perfused with ice-cold PBS. Brains were collected and bisected along the midline. The left hemisphere was fixed in 4% paraformaldehyde overnight at 4°C, followed by immersion in 30% sucrose for 72 h, whereas the right hemisphere was used fresh or snap-frozen for downstream analyses. For histological analyses, brain sections were prepared at 30 μm using an NX70 cryostat (Thermo Fisher Scientific) and stored in cryoprotective medium until use. Sections were permeabilized and blocked in TBS containing 0.1% Triton X-100 and 5% bovine serum albumin (BSA) for 1 h at room temperature. Sections were subsequently stained with X-34 (Sigma-Aldrich), SYTOX Green (Thermo Fisher Scientific), and Oil Red O (Abcam) according to the manufacturers’ instructions. Images were acquired using a Keyence BZ-X fluorescence microscope or a STELLARIS confocal microscope (Leica). Imaging settings were kept identical across experimental groups to ensure comparability. Z-stack images were acquired where applicable, and maximum-intensity projections were generated for subsequent analysis by an experimentally blinded investigator.

### Mouse brain single-cell RNA-sequencing (scRNA-seq) library construction

For scRNA-seq sample preparation for mouse brains, please refer to Supplementary Information. scRNA-seq libraries were generated using the 10× Genomics Chromium Controller and Chromium Single Cell 3’ v4 Reagent Kits (10× Genomics), according to the manufacturer’s instructions. Briefly, cells were concentrated to approximately 1,000 cells/µL, and 18,000 cells were loaded per channel to generate single-cell gel bead-in-emulsions (GEMs). Barcoded cDNA was subsequently amplified, fragmented, A-tailed, ligated to adapters, and amplified by index PCR. Final libraries were quantified using the Qubit High Sensitivity DNA assay, and their size distributions were assessed using a High Sensitivity DNA chip on an Agilent 2200 Bioanalyzer. All libraries were sequenced on an Illumina platform using 150-bp paired-end sequencing.

### Mouse brain single-cell RNA-seq analysis

scRNA-seq data were processed using the R package *Seurat*^52^. Quality control was performed independently for each sample using *miQC*, which jointly models the number of detected genes and the proportion of mitochondrial transcripts to identify low-quality cells, with a posterior probability cutoff of 0.75. Ambient RNA contamination was estimated using DecontX. Cells with ≤200 detected genes or an estimated contamination level ≥20% were excluded. Potential doublets were identified and removed using DoubletFinder.

Gene expression data were normalized using SCTransform, followed by principal component analysis (PCA) and Harmony-based integration to account for sample-specific variation. Graph-based clustering and uniform manifold approximation and projection (UMAP) were performed using the first 20 Harmony-corrected dimensions, with a clustering resolution of 0.15. Cell types were annotated based on canonical markers and cluster-specific gene expression signatures.

Microglia were extracted for further subclustering. Microglial subpopulations were annotated based on their characteristic transcriptional signatures, including homeostatic microglia (HOM), stage 1 and stage 2 disease-associated microglia (DAM1 and DAM2), microglia with elevated mitochondrial and ribosomal gene expression (Mito/Ribo-high), and MHC-II-expressing microglia (MHC-II). Differential gene expression analysis was performed across treatment groups within individual microglial subpopulations using MAST, with sex and the proportion of mitochondrial transcripts included as covariates. Genes detected in at least 10% of cells in either group were included in differential expression testing. GSEA was performed as described above using the mouse gene annotation database *org.Mm.eg.db*, with genes ranked by the signed −log_10_ *P* value based on the direction of differential expression.

## Data availability

All findings of this study are presented in the main text and Supplementary Information. Additional data are available from the corresponding author upon reasonable request after publication.

## Code availability

The analysis source code of this study is available from GitHub (https://github.com/MINGLab-ComputationalBiology/APOE4-drives-stage-specific-brain-lipid-dyshomeostasis-in-AD).

## Acknowledgements

We gratefully thank all the participants and their families and acknowledge the contributions of the staff in Administrative, Clinical, Biomarker, and Biostatistics Cores at Mayo Clinic Study of Aging, Mayo Clinic Blood Bank, and Mayo Clinic Alzheimer’s Disease Research Center. We would also like to thank Zengjie Xia (HKUST), Yue Gao (Xiamen University), and Sin Man Lam (LipidALL) for valuable advice on image analysis, electrophysiology experiments, and lipidomics data analysis in this study respectively. We also thank the Biosciences Central Research Facility (HKUST) for providing plasma lipidomics services and technical support in this study.

## Funding

This study was supported by NIH grants R01 AG057181 and U19 AG069701 (to G.B. and T.K.), R01 AG061729 (to X.H.), R01 AG071226, R01 AG068034, and R01 AG081203 (to T.K.), U01 AG006786, P30 AG062677, and U19 AG102336 (to R.C.P.), a grant from the BrightFocus Foundation (to G.B.), grants from the Cure Alzheimer’s Fund (to G.B.), grants from the Science and Technology Development Fund, Macau SAR (FDCT) (0145/2025/AFJ, 0040/2025/ITP1, and 0010/2023/AKP) (to C.M.), a grant from National Science Foundation of China (32600875) (to C.M.), a grant from the University of Macau (MYRG-GRG2024-00272-FHS) (to C.M.), grants from Lingang Laboratory (LGL-3143) (to G.B. and C.M.), and in part by the InnoHK initiative of the Innovation and Technology Commission of the Hong Kong Special Administrative Region Government (to G.B.), a grant from the Innovation and Technology Commission (ITCPD/17-9) (to G.B.), and the Research Grants Council of Hong Kong (the General Research Fund, 16100424 and 16101825, the Theme-Based Research Scheme, T12-611/25-N, the NSFC/RGC Joint Research Scheme, N_HKUST639/25, and JLFS/M-604/24) (to G.B.). The research work described in this paper was conducted at the Mayo Clinic Florida and in the JC STEM Lab of Neurobiology and Therapeutics of Alzheimer’s Disease funded by The Hong Kong Jockey Club Charities Trust at the HKUST. J.Y.L.L is supported by JC STEM Early Career Research Fellowship from The Hong Kong Jockey Club Charities Trust.

## Author contributions

G.B. developed the research concept. G.B., C.-C.L., C.M., and J.Y.L.L. designed the experiments and supervised the study. Z.N., J.Y.L.L., S.W., and C.M. performed the statistical and bioinformatics analyses. Z.N., J.Y.L.L., X.L., K.L.T., J.W., W.Z., and Y.C. performed experiments for subsequent validations. C-C.L., Z.L., Y.A.M., N.W., M.D., T.K., R.C.P., M.E.M., and D.W.D. identified and provided the human samples and related demographic and pathological information. J.P., Z.W., and H.K.S. performed the proteomics analysis while X.H. performed the lipidomics analysis in this study. C-C.L., Z.N., J.Y.L.L., S.W., C.M., and G.B. drafted the manuscript. C.-C.L., E.L.R., P.H., C.M., and G.B. contributed the knowledge and/or the expertise in the project. All authors read and approved the submitted version of the manuscript.

## Conflict of interest

R.C.P. is a consultant for Roche Inc., Genentech Inc., Eli Lilly and Co., Eisai Inc., and Nestle Inc, and receives royalties from Oxford University Press and UpToDate and educational materials for Medscape. C.-C.L. is currently an employee of Simcere of America. Y.A.M. is currently an employee of SciNeuro Pharmaceuticals. E.L.R. holds a patent related to the therapeutic use of apoE lipid discs. T.K. has served on scientific advisory boards for Path Biotech LLC. All other authors declare no competing interests.

## Declaration of generative AI and AI-assisted technologies used

During the preparation of this work, the authors used Google Gemini and ChatGPT to assist with text and figure polishing. After using these tools/service, the authors reviewed and edited the content as needed and take full responsibility for the content of the publication.

